# The trans-synaptic transfer of pathological tau in the mouse retinocollicular pathway is SNAP25-dependent

**DOI:** 10.64898/2026.12.18.775174

**Authors:** Chiara Panzi, Anna Masato, Elena Novelli, Skye Stuart, Edoardo Moretto, Rosellina Guarascio, Michael E. Cheetham, Matteo Caleo, Laura Restani, Giampietro Schiavo

## Abstract

The prion-like propagation of pathological tau along synaptically connected brain regions is a hallmark of Alzheimer’s disease and related tauopathies, with the anatomical spread of pathological tau correlating closely with cognitive decline. How tau is released from pre-synaptic terminals, and whether it reaches post-synaptic sites in recipient neurons, however, remain poorly defined *in vivo*. Here, we exploited the mouse retinocollicular pathway to test whether the trans-synaptic spread of human tau (hTau) *in vivo* is SNARE-dependent. Intravitreal injection of AAV2 encoding eGFP-T2A-hTau 1N4R, either wild-type (WT) or P301S mutant, transduced retinal ganglion cells (RGCs), resulting in anterograde transport of hTau to axon terminals in the superior colliculus (SC). Here, hTau was detected in eGFP-negative acceptor neurons, indicating extracellular release and trans-synaptic transfer. Intracranial delivery into the SC of botulinum neurotoxin type A (BoNT/A), which cleaves SNAP25 and blocks SNARE-dependent exocytosis at RGC terminals, significantly reduced the transfer of mutant, but not WT hTau, demonstrating that the release of pathological tau relies on SNAP25-mediated exocytosis. Transferred P301S hTau accumulated within Homer1-positive post-synaptic domains, and this post-synaptic accumulation was abolished by BoNT/A injection in the SC. Together, these results establish that pathological tau is released via a SNAP25-dependent mechanism *in vivo*, which enables its spread to the post-synaptic area of acceptor neurons. This provides a mechanistic basis for the trans-synaptic propagation of pathological tau and identifies SNAP25-dependent exocytosis as a tractable target for slowing the spread of tauopathies.

**Highlights:**

- Tauopathies progress as pathological tau protein spreads along connected neural circuits
- The mouse retinocollicular pathway can be used to study neuron-to-neuron tau transfer *in vivo*
- Pathological tau release and transfer to post-synapses is SNAP25-dependent
- Physiological tau release is unaffected by SNAP25 cleavage
- This is a druggable release mechanism to slow the spreading of tau pathology

## Introduction

Tau is a microtubule-associated protein encoded by the *MAPT* gene on chromosome 17q21.31. Alternative splicing of exons 2, 3 and 10 generates six isoforms in the adult human central nervous system, ranging from 352 to 441 amino acids and differing in their number of N-terminal inserts (0N, 1N, 2N) and microtubule-binding repeats (3R, 4R) (Goedert and Jakes, 1990). Under physiological conditions, tau modulates microtubule stability and regulates axonal transport. In Alzheimer’s disease (AD) and other tauopathies, tau becomes hyperphosphorylated and aggregates into neurofibrillary tangles (Cipriani et al., 2011). A defining feature of AD is that tau pathology spreads through the brain in a stereotypical pattern that follows anatomical connectivity from the locus coeruleus and entorhinal cortex to the hippocampus and subsequently to the neocortex (Braak et al., 2006; Braak and Braak, 1991). This hierarchical progression strongly suggests that tau propagates trans-synaptically between connected neurons (Hoenig et al., 2018; Vogel et al., 2020) and correlates with the cognitive decline observed in AD patients (Braak et al., 2006). Consistent with a prion-like process, the spread of AD-derived tau seeds *in vivo* increases by aging and by conformational template matching (Nies et al., 2021).

Several mechanisms have been proposed for tau release. Tau has been found associated with different organelles, including exosomes (Saman et al., 2012; Wang et al., 2017), ectosomes (Dujardin et al., 2014) and synaptic vesicles (McInnes et al., 2018), and can be secreted through active exocytosis and unconventional secretion pathways (Katsinelos et al., 2021, 2018; Nickel and Rabouille, 2009). Extracellular tau has been detected both within extracellular vesicles (Fowler et al., 2024; Gabrielli et al., 2022) and in a free, membrane-independent form (Pooler et al., 2013), with free tau representing the majority of extracellular tau in cultured neurons (Dujardin et al., 2014). The relative contribution of each pathway to tau propagation *in vivo* remains unclear and is likely to depend on the tau species, disease stage, and neuronal activity. Indeed, tau release is enhanced by synaptic activity (Pooler et al., 2013; Wu et al., 2016; Yamada et al., 2014), and by physiological stressors, such as glucocorticoids, which stimulate the activity-dependent secretion of vesicle-free tau (Yu et al., 2024). Phosphorylated and misfolded tau species accumulate at synapses in post-mortem AD brain (Colom-Cadena et al., 2023; Pickett et al., 2019; Tai et al., 2012), and the burden of synaptic oligomeric tau correlates with cognitive decline (Singh et al., 2020).

Tau interacts with several components of the synaptic release machinery, including the soluble *N*-ethylmaleimide-sensitive factor attachment protein receptor (SNARE) proteins (Lee et al., 2021; Pilliod et al., 2020; Tracy et al., 2022). The neuronal SNARE complex, comprising syntaxin-1, 25 kDa synaptosomal-associated protein (SNAP25) and vesicle-associated membrane protein (VAMP)/synaptobrevin, is essential for the fusion of synaptic vesicles and other secretory organelles to the plasma membrane (Jahn and Fasshauer, 2012). Clostridial neurotoxins provide specific tools to dissect the contribution of individual SNARE proteins to tau release (Mazzo et al., 2022; Panzi et al., 2023). Botulinum neurotoxin type A (BoNT/A) specifically cleaves SNAP25, generating a characteristic fragment (cleaved SNAP25, cl.SNAP25) that can be detected with antibodies specific for the newly generated peptide (Antonucci et al., 2008; Caleo et al., 2018; Restani et al., 2011). Using synaptosomes isolated from tauopathy mouse models and AD patient brains, Mazzo *et al*. demonstrated that BoNT/A reduces the release of pathological tau, implicating SNAP25-dependent exocytosis in synaptic tau secretion (Mazzo et al., 2022). Panzi *et al*. extended these findings to primary hippocampal neurons, showing that BoNT/A selectively reduces the activity-dependent axonal release of the human Tau (hTau) P301S mutant, whereas hTau WT release was unaffected (Panzi et al., 2023). Together, these results suggest that pathological and physiological hTau may utilize distinct release routes, with the SNARE machinery playing a selective role in the secretion of hyperphosphorylated, aggregation-prone tau species. However, the presence of this mechanism in intact brain tissue remains unproven.

The mouse visual system offers an attractive model to study trans-synaptic tau transfer *in vivo*. Retinal ganglion cells (RGCs) project via the optic nerve to the superior colliculus (SC) and dorsal lateral geniculate nucleus (LGN), forming largely unidirectional synaptic connections (Ellis et al., 2016; Martersteck et al., 2017). Approximately 85–90% of mouse RGCs project to the SC (Ito and Feldheim, 2018), making it the primary target for analysis.

In this study, we used the retinocollicular pathway to address whether synaptic hTau release relies on SNARE-mediated exocytosis *in vivo* and whether modulating this process affects the levels of post-synaptic hTau in acceptor neurons. Here we show that hTau release *in vivo* requires SNAP25-dependent exocytosis, as the intracranial injection of BoNT/A selectively reduces P301S hTau transfer in the SC. Moreover, we show that mutant hTau displays preferential accumulation at Homer1-positive post-synaptic domains, a process abolished by SNAP25 cleavage.

## Results

### AAV-mediated expression of hTau and eGFP in the retinocollicular pathway

To investigate the trans-synaptic transfer of hTau *in vivo*, we exploited the mouse retinocollicular pathway. By expressing hTau specifically in RGCs through the intravitreal injection of adeno-associated viral (AAV) vectors, we were able to visualize the presence of hTau in axon terminals and its subsequent release in the SC. Briefly, AAV2 vectors encoding eGFP-T2A-hTau 1N4R (WT or P301S) under the control of the human synapsin promoter were injected bilaterally into the vitreous of adult C57BL/6J mice (**Figure 1A**, **Figure S1A**). The bicistronic design ensured stoichiometric co-expression of eGFP and hTau from a single transcript; after T2A self-cleavage, eGFP and hTau separately localized in the soma, along axons and at nerve terminals of transduced neurons (Wegmann et al., 2019, 2017). Donor neurons were positive for both eGFP and hTau, whereas acceptor neurons receiving hTau by trans-synaptic transfer were expected to be hTau-positive, but eGFP-negative (**Figure 1B**). Expression and co-localisation of eGFP and hTau were confirmed in primary hippocampal neurons transfected with the AAV constructs, showing differential subcellular distribution of eGFP and hTau WT/P301S (**Figure S1B**). Cleavage of the T2A peptide and separate expression of eGFP and hTau WT/P301S was confirmed by western blot (**Figure S1C**), where hTau was detected by the human tau specific antibody Tau13 (Combs et al., 2016), whereas the endogenous mouse tau could be observed with the anti-tau DA9 antibody.

**Figure 1.**
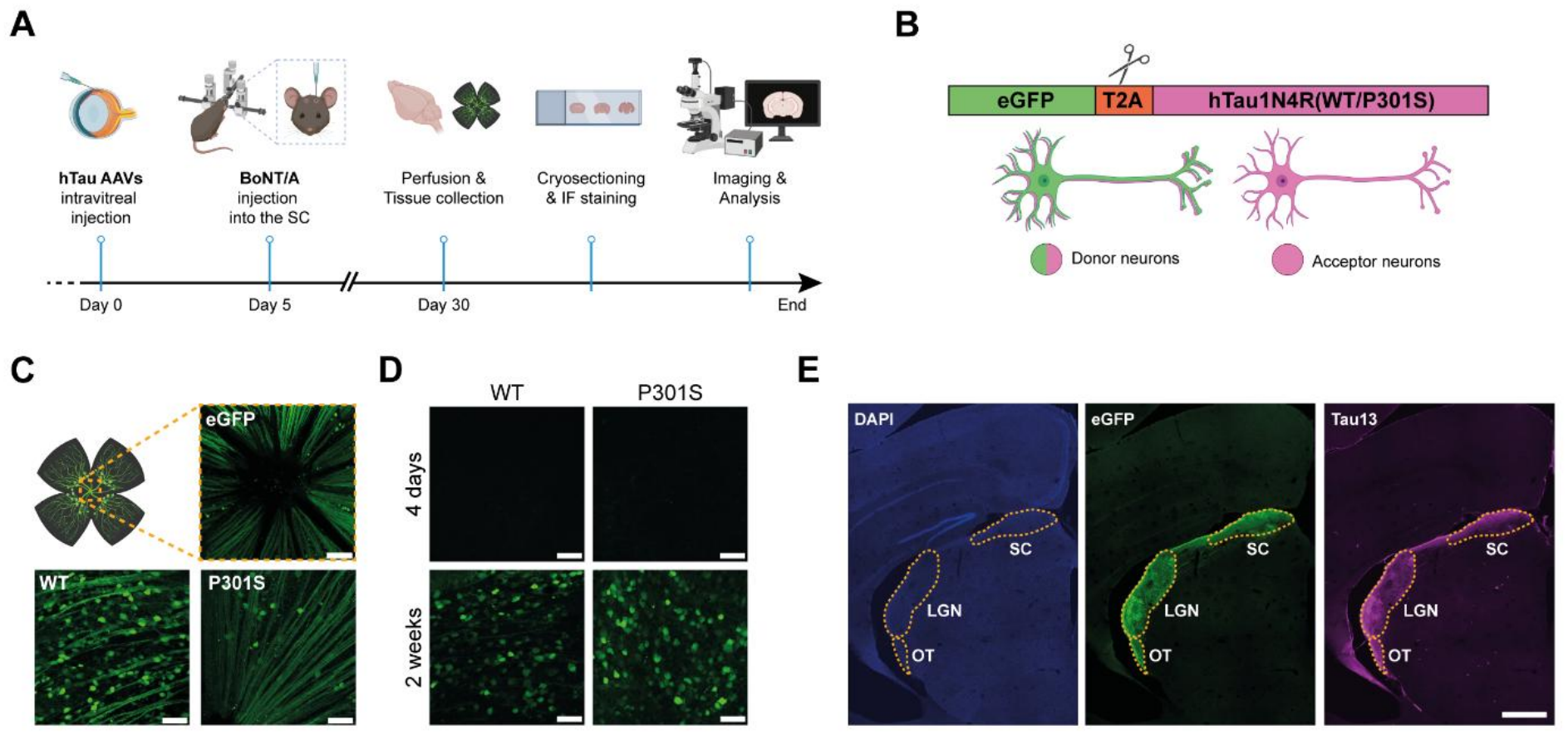
Experimental design and AAVs expression in the retinocollicular pathway. (**A**) Schematic representation of the *in vivo* experimental timeline. Briefly, mice received a bilateral intravitreal injection of AAV2 vectors encoding eGFP-T2A-hTau1N4R (WT or P301S); five days later, a subgroup of mice were bilaterally injected with BoNT/A in the SC; all mice were sacrificed thirty days after intravitreal injections and perfused with 4% PFA; brains and retinas were collected. Coronal brain slices were stained and imaged using a spinning disk confocal microscope. (**B**) Schematic of the eGFP-T2A-hTau1N4R transcript. The scissor indicates the site where the self-cleavage of the T2A peptide occurs. AAV transfected neurons are positive for both eGFP and hTau (donor neurons, green and magenta), whilst neurons receiving hTau upon interneural transfer are predicted to be only hTau-positive (acceptor neurons, magenta). Schematics created using Biorender.com. (**C**) Representative images of eGFP expression in the retina of animals injected in the vitreous with eGFP-T2A-hTau1N4R (WT/P301S) AAVs, where eGFP is detected in RGCs somata and axons. Scale bar: 50 μm. (**D**) Representative images of retina of animals sacrificed four days and two weeks after intravitreal injection of eGFP-2A-hTau1N4R(WT/P301S) AAVs. A strong eGFP signal is only detected at the later timepoint. Scale bar: 50 μm. (**E**) Representative coronal brain slices thirty days after intravitreal injection with an AAV encoding eGFP-2A-hTau1N4R(P301S), showing co-expression of eGFP (green) and hTau (detected with the Tau13 antibody; magenta) along the retinocollicular pathway in the SC, LGN and OT. Nuclei are stained with DAPI (blue). Scale bar: 500 μm.

Five days after AAVs injection, a subset of mice received bilateral stereotaxic injections of BoNT/A holotoxin into the SC, and all animals were sacrificed 30 days post-intravitreal AAV injection (**Figure 1A**). Robust eGFP fluorescence was observed in RGC somata and axons of the retina in both WT and P301S groups (**Figure 1C**), confirming efficient transduction. To establish the time course of transgene expression, retinas were examined at four days and two weeks post-injection. eGFP was barely detectable at four days but clearly visible by two weeks (**Figure 1D**), confirming that BoNT/A injection at day 5 precedes substantial transgene expression and therefore acts on terminals as hTau accumulates. Consistently, strong eGFP and hTau signals were detected in all the relevant regions of the retinocollicular pathway in the optic tract (OT), the SC and LGN (**Figure 1E**).

### BoNT/A is catalytically active at RGC terminals

To verify that the intracranially injected BoNT/A was active at RGC terminals, SC sections were immunostained for cl.SNAP25 with a specific antibody only targeting the truncated protein. In a pilot experiment in which BoNT/A was injected unilaterally, cl.SNAP25 was detected predominantly in the injected SC, with weaker signal in the contralateral SC, which is consistent with a trans-synaptic spread of the toxin (Restani et al., 2011) (**Figure 2A**). Based on this observation, we used bilateral BoNT/A injections for all subsequent experiments. Importantly, cl.SNAP25 was clearly detected in the SC of treated animals and was undetectable in non-injected controls (**Figure 2B**), confirming antibody specificity. Quantification of cl.SNAP25 intensity revealed no significant difference between hTau WT or P301S BoNT/A-treated groups (**Figure 2C**), indicating comparable toxin activity across injected mice, thus excluding differential SNAP25 cleavage as a confounding factor in downstream analyses.

**Figure 2.**
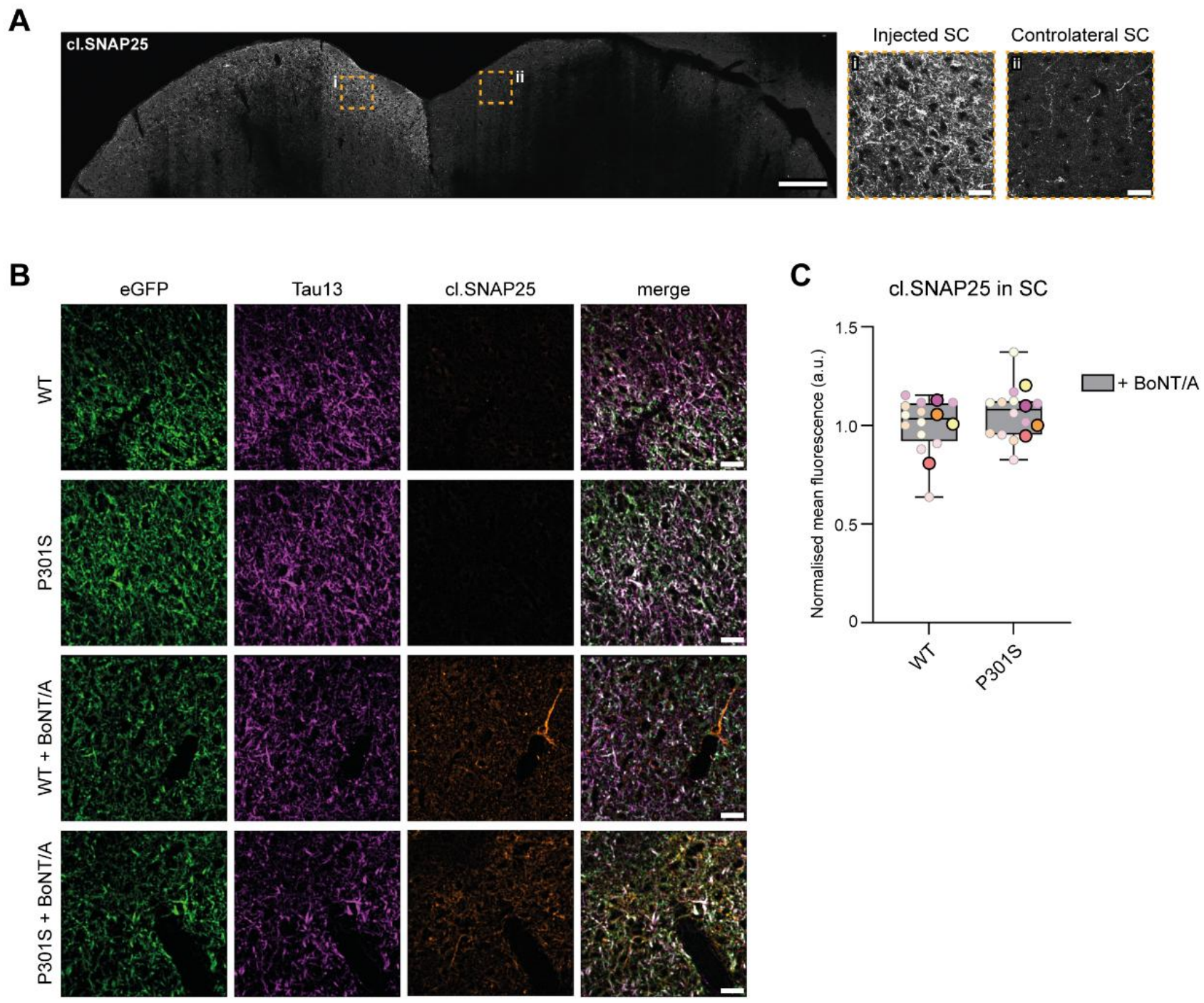
SNAP25 is cleaved by BoNT/A in the superior colliculus. (**A**) Representative image of cl.SNAP25 (grey scale) twenty-five days after BoNT/A unilateral injection in the left SC, showing accumulation of cleaved SNAP25 in RGC terminals of the injected side (i) compared to the non-injected (ii). Scale bar: 200 μm (tile scan) and 20 μm (insets). (**B**) Single z-plane representative images of the SC of mice after intravitreal injection with an AAV encoding eGFP-T2A-hTau1N4R(WT/P301S) at day 0, and BoNT/A (or uninjected controls) in the SC at day 5. The tandem expression of eGFP (green) and hTau (magenta) is shown, together with detectable levels of cl.SNAP25 (orange) only in mice that received bilateral BoNT/A injection in the SC. Scale bar: 25 μm. (**C**) Quantification of cl.SNAP25 mean fluorescence intensity in the SC of mice injected with BoNT/A, normalised to the average value in the SC of hTau WT expressing animals. Data showed in the box plot were collected from four animals per group, three sections per animal (smaller dots, colour coded by animal). Unpaired two-tailed t-test with Welch’s correction was used to compare WT vs. P301S cl.SNAP25 mean fluorescence intensities per animal (larger dots in the graph; ns p>0.05).

### The transfer of hTau P301S mutant in the superior colliculus is higher than hTau WT and significantly reduced by BoNT/A

To quantify transgene expression, we imaged multiple fields within the eGFP-positive SC across three sections per animal (**Figure 3A**, **Figure S2A**). The normalised intensity of eGFP was comparable across all four experimental groups confirming equivalent transduction. Consistently, total hTau intensity within the eGFP domain did not significantly differ across groups (**Figure 3C-D**, **Figure S2B**), indicating that neither BoNT/A nor the P301S mutation altered hTau expression or its localization in RGC axons reaching the SC. Equivalent eGFP and total hTau expression were confirmed in the OT (**Figure S3**).

**Figure 3.**
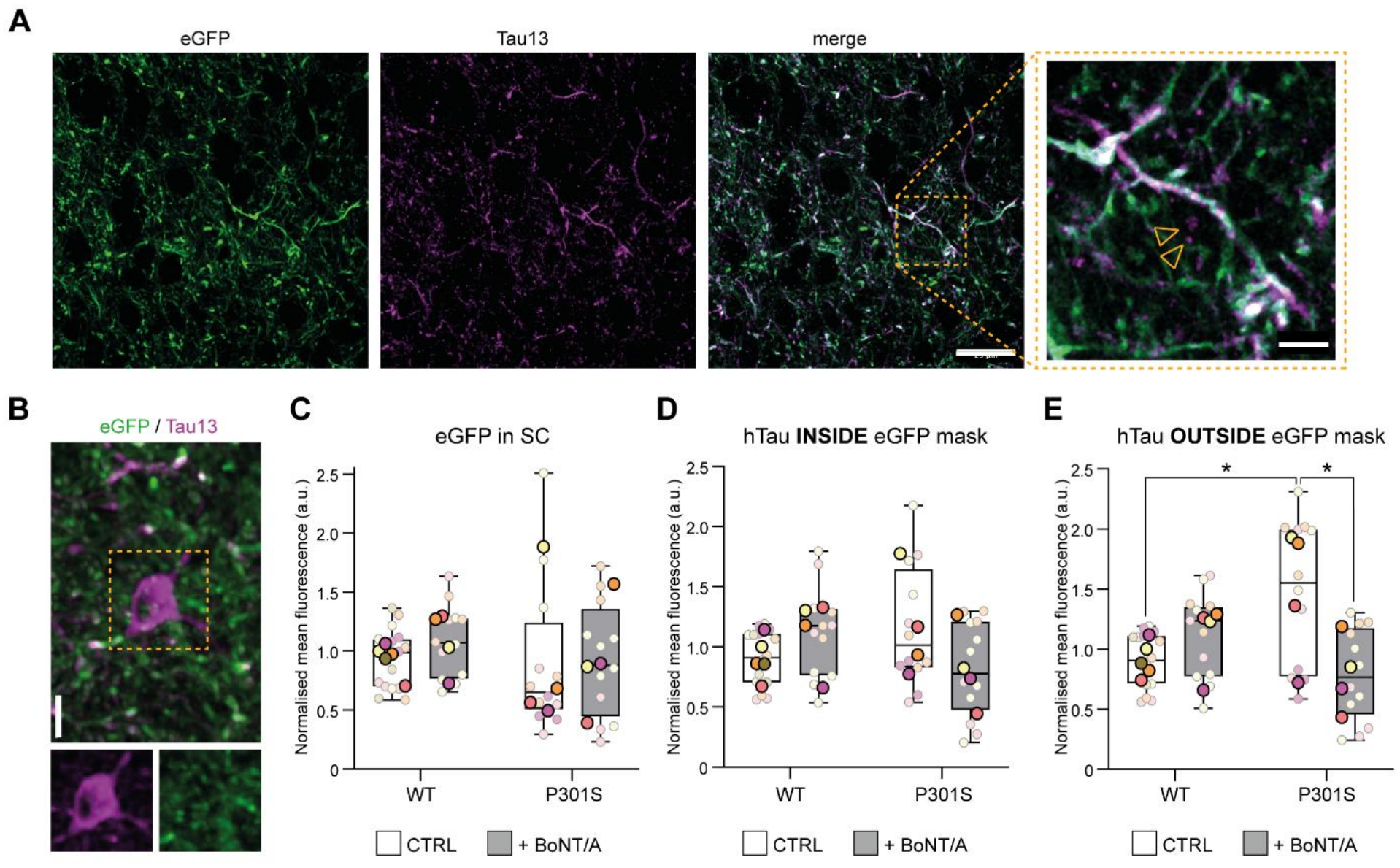
Mutant hTau release is reduced by BoNT/A in the superior colliculus. (**A**) Representative image of the SC of a mouse injected with the hTau 1N4R (WT) AAV, showing tandem expression of eGFP (green) and hTau (Tau13, magenta) in RGC axon terminals (insert). In some instances, only hTau-positive elements were detected suggesting hTau transfer in acceptor cells (orange arrowheads). Scale bar: 25 μm and 5 μm (insert). (**B**) Representative image of an acceptor neuron found in the SC of an animal injected with the hTau 1N4R (WT) AAV, which appears Tau13-positive (magenta) and eGFP-negative (green), as highlighted in the inset. Scale bar: 10 μm. Quantification of mean fluorescence intensity of (**C**) eGFP, (**D**) hTau inside the eGFP mask and (**E**) hTau outside the eGFP mask in the SC of animals injected with hTau (WT/P301S) AAVs in the vitreous at day 0 and with BoNT/A (or control) in the SC at day 5. All mice were then perfused at day 30. Values were normalised for the fluorescence intensity in the WT ± BoNT/A samples processed during the same immunofluorescence batch. Data showed in the box plot were collected from four animals per group (five animal in WT CTRL group), three sections per animal. Two-way ANOVA with uncorrected Fisher’s multiple comparison test was used to compare the mean fluorescence intensities per animal (larger dots in the graph; ns p>0.05, * p<0.05).

High-magnification imaging confirmed that eGFP and hTau signals largely overlapped at RGC axon terminals (**Figure 3A**). However, a small fraction of hTau signal was consistently detected outside eGFP-positive areas (**Figure 3A**, arrowheads), suggesting hTau release. Occasional acceptor neurons filled with hTau (positive for hTau but negative for eGFP) were observed in the SC neuropil (**Figure 3B**), providing direct evidence of neuron-to-neuron hTau transfer in this system. Positive acceptor somata were rare, likely reflecting the greater physical distance between injection and analysis sites compared with entorhinal–hippocampal circuits.

To systematically quantify hTau release, we segmented eGFP-positive domains (transduced RGC terminals) and measured the hTau signal outside these areas (hTau outside eGFP mask), representing tau released from terminals and/or taken up by surrounding cells (**Figure S2C**). The normalised intensity of “hTau outside eGFP mask” was significantly higher in hTau P301S than in hTau WT transduced animals (**Figure 3E**), confirming enhanced release of mutant hTau. Intracranial BoNT/A significantly reduced hTau outside eGFP in hTau P301S-expressing animals, whereas WT hTau release was unaffected (**Figure 3E**). This selective, SNAP25-dependent release of P301S tau *in vivo* recapitulates the activity-dependent effect previously observed in primary neurons cultured in microfluidic devices (Panzi et al., 2023) and indicates that pathological and physiological tau may engage distinct release routes.

### Mutant hTau transfer to post-synaptic areas requires functional SNAP25

We then sought to investigate whether released hTau in the SC accumulated in acceptor neurons at post-synaptic sites. To this aim, we stained brain slices for Homer1, an established post-synaptic marker. Using high resolution imaging, we detected Tau13 signal within a Homer1-mask in areas devoid of eGFP (**Figure 4A**, arrowheads in the insets), supporting hTau transfer to acceptor neurons. We then quantified the percentage of hTau released by donor neurons (hTau outside eGFP mask) and colocalizing with Homer1 (transferred hTau in Homer1-positive domains) relative to the total hTau levels per image (**Figure S4**).

**Figure 4.**
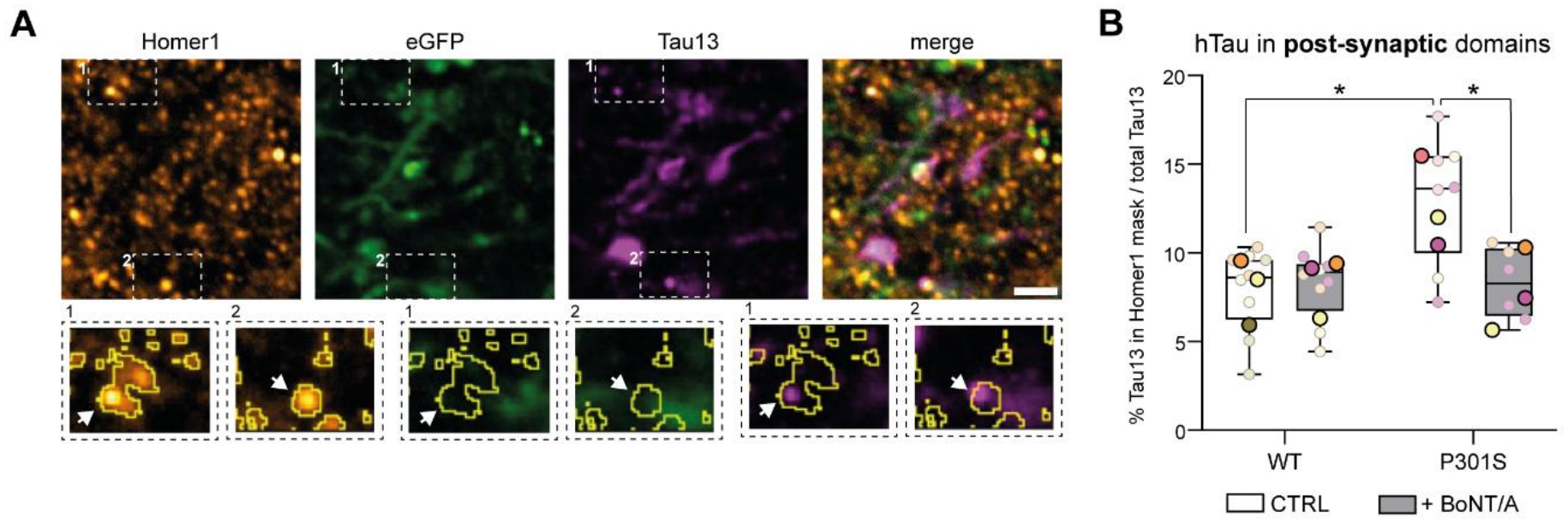
Mutant hTau transfer to the post-synaptic compartment is reduced by BoNT/A in the superior colliculus. (**A**) High resolution images of the SC in an animal injected with the hTau P301S AAV, showing tandem expression of eGFP (green), hTau (Tau13, magenta) and the post-synaptic marker Homer1 (orange). Scale bar: 2 μm. The white arrowheads in the insets show examples of hTau transfer in the post-synaptic domains of acceptor neurons which are eGFP-negative (the yellow lines show the Homer1 mask). (**B**) Quantification of the percentage of mean fluorescence intensity of Tau13 outside eGFP mask and inside Homer1 mask relative to total Tau13 per image, in the SC of animals injected with hTau (WT/P301S) AAVs in the vitreous at day 0 and with BoNT/A (or control) in the SC at day 5. All mice were then perfused at day 30. Data showed in the box plot were collected from three animals per group, up to three sections per animal. Two-way ANOVA with uncorrected Fisher’s multiple comparison test was used to compare the mean fluorescence intensities per animal (larger dots in the graph; ns p>0.05, * p<0.05).

We detected a 1.6-fold increase of hTau P301S transfer to post-synaptic areas in acceptor neurons as compared to hTau WT (**Figure 4B**). Consistently, the percentage of hTau P301S accumulating at the post-synaptic sites was significantly inhibited by BoNT/A injection in the SC, thus confirming the SNAP25-dependent neuron-to-neuron transfer of pathological hTau *in vivo*.

## Discussion

Using the mouse retinocollicular pathway, we provided further insights on the mechanism of trans-synaptic transfer of hTau *in vivo*. We showed that hTau expressed in RGCs is released in the SC, with the P301S mutation exacerbating hTau release as compared to WT hTau. Moreover, the inhibition of hTau P301S spreading by BoNT/A injection in the SC provides direct evidence that SNAP25-dependent exocytosis contributes to pathological tau release from pre-synaptic terminals and neuron-to-neuron transfer.

These findings extend previous *in vitro* observations that BoNT/A reduces pathological tau release from functional synaptosomes isolated from AD and a mouse tauopathy model, and from primary hippocampal neurons cultured in microfluidic chambers (Mazzo et al., 2022; Panzi et al., 2023). Here, intracranial administration of BoNT/A in the SC ensured that the toxin acted mainly locally at RGC terminals. Quantitative analysis of cl.SNAP25 signal confirmed that BoNT/A activity did not affect eGFP or hTau expression in the OT or SC, thus ruling out effects on transgene expression, axonal transport or neuronal viability, consistent with the established safety profile of BoNT/A at these doses (Pirazzini et al., 2017). Of note, BoNT/A activity did not completely abolish tau release in the SC, suggesting that additional, SNAP25-independent routes also contribute to hTau release (both WT and mutant), including extracellular vesicle release (Dujardin et al., 2014; Fowler et al., 2024; Wang et al., 2017), tunnelling nanotubes and vesicle-free secretion driven by neuronal activity, stress or impaired degradative pathways (Chastagner et al., 2020; Guarascio et al., 2020; Mazzo et al., 2022; Yu et al., 2024). The relative contribution of each route likely depends on tau species, disease stage, and activity state.

The increased secretion of hTau P301S compared to WT is consistent with this mutation causing tau misfolding and aggregation (Allen et al., 2002; Yoshiyama et al., 2007) and with the preferential secretion of misfolded species from diseased neurons (Wegmann et al., 2015). Mutant tau is also less efficiently degraded by lysosomal proteases (Sampognaro et al., 2023), which may increase the intracellular pool available for secretion. The selective sensitivity of hTau P301S release to BoNT/A activity, which was observed both *in vitro* and *in vivo*, supports the view that pathological and physiological hTau engage distinct release mechanisms, with SNAP25 driving the fusion of organelles distinct from synaptic vesicles, such as secretory lysosomes or other synaptic compartments undergoing regulated secretion (Lathuilière et al., 2017).

Recent work in human synaptosomes further indicates that amyloid-β oligomers promote the binding and internalisation of tau oligomers at synapses, reinforcing a trans-synaptic route of uptake (Kadamangudi et al., 2024). Post-synaptic densities, marked by scaffolding proteins such as Homer1, are the primary sites of excitatory synaptic input on dendrites (Sheng and Kim, 2011). The presence of pathological tau at post-synaptic sites has been implicated in synaptic dysfunction and dendritic spine loss (Alfaro-Ruiz et al., 2022; Hoover et al., 2010; Ittner et al., 2010). Several mechanisms of tau uptake at post-synaptic sites may be involved e.g., clathrin-mediated endocytosis, micropinocytosis and lipid microdomain-driven endocytosis, with different contribution from each pathway depending on tau conformation and aggregation state (De La-Rocque et al., 2021). Of note, we found that only a fraction of released hTau was accumulating in post-synaptic domains in acceptor neurons (in the range of 5-15%), posing the question of the fate of the remaining released hTau. Several lines of evidence support the role of glia in the removal of pathological tau from the extracellular space, often with detrimental consequences in the regulation of neuroinflammatory responses and exacerbation of tau pathology (Kwon and Koh, 2020; Odfalk et al., 2022; Perea et al., 2018).

The visual system offers distinct advantages for studying tau propagation. Its largely unidirectional organisation provides a simplified pathway to examine tau spread, reducing the confounding effects derived by the study of recurrently connected circuits, such as the entorhinal–hippocampal system (De Calignon et al., 2012; Wegmann et al., 2019). Compartmentalization between the eye and brain recreates a separation analogous to microfluidic chambers, enabling donor/acceptor discrimination via eGFP-positive and negative neurons respectively, while the efficiency of RGC transduction and the well-characterized retinorecipient anatomy enable quantitative analyses.

However, our experimental approach presents some limitations. First, AAV-based overexpression produces supra-physiological tau levels which may partially overload clearance pathways. Second, we and others noted that AAV2/2 particles can occasionally transfer trans-neuronally (Zingg et al., 2017), underscoring the value of the mask-based “hTau outside eGFP” readout, which does not rely on acceptor-cell identification. Finally, it is unclear whether the SNAP25-dependent mechanism of mutant hTau release in the retinocollicular pathways can be generalized to the cortical and hippocampal circuits affected in AD. Furthermore, longer time points will be needed to determine whether post-synaptic hTau seeds endogenous mouse tau to promote further propagation. Complementary human systems, including iPSC-derived neurons developing progressive tau inclusions and supporting propagation will help bridging to human disease dynamics (Parra Bravo et al., 2024).

Demonstrating that BoNT/A reduces pathological tau release *in vivo* has therapeutic implications. While BoNT/A itself is unsuitable as a tauopathy therapeutic owing to its effects on neuromuscular transmission, identifying SNAP25-dependent exocytosis as a release mechanism pinpoints the secretory organelles as targets for selectively inhibiting pathological tau propagation. The high sensitivity of the hTau P301S mutant to BoNT/A further suggests that such interventions could spare physiological tau release. In this regard, we previously demonstrated that treatment with metabotropic glutamatergic receptor 2/3 (mGluR2/3) agonists significantly reduced pathological tau release from synaptosomes isolated from mouse models of tauopathies and AD brains, as well as tau spreading in cultured neurons (Mazzo et al., 2022). This effect most likely relies on the G-protein ß/Ɣ-mediated sequestration of SNAP25 which functionally mimics BoNT/A activity (Zhang et al., 2011). Pharmacological strategies that combine inhibition of the pre-synaptic release of pathological tau (i.e., by targeting G-protein couple receptors), with blockade of post-synaptic uptake could be further explored as a synergistic approach against “neuron-to-neuron” tau spreading.

## Materials and Methods

### Animals

All procedures were approved by the UCL Queen Square Institute of Neurology Ethical Review Committee and performed under UK Home Office license in accordance with the Animals (Scientific Procedures) Act 1986. Procedures performed in Pisa (IT) complied with EU Directive 2010/63/EU. Adult C57BL/6J mice (8–10-week-old) were housed on a 12 h light/dark cycle with *ad libitum* access to food and water. For the *in vivo* experiments, four to five animals were used in each experimental group.

### AAV vectors and intravitreal injections

AAV2/2 vectors encoding eGFP-T2A-human 1N4R tau (WT or P301S) under the human synapsin promoter (original plasmids kindly gifted by Prof Marc Busche, UK DRI at UCL) were produced by the UCL GeneTxNeuro Vector Core Facility. For procedures performed at UCL (UK), mice were anaesthetized with ketamine (60 mg/kg) and medetomidine (1 mg/kg, i.p.); in Pisa (Italy), mice were anaesthetised with a solution of tribromoethanol (250 mg/kg). A 34-gauge Hamilton needle was inserted through the sclera adjacent to the *ora serrata* into the vitreous cavity under direct visualisation, and 1.2 µL containing 8 × 10^12^ viral genomes were injected bilaterally. Mice recovered with atipamezole (1.25 mg/kg).

### Intracranial BoNT/A injection

A commercial BoNT/A preparation (onabotulinumtoxin A; Botox, Allergan; 10 U/kg) was used in this study. Five days after intravitreal injection, mice were anaesthetized with ketamide hydrochloride (90 mg/kg) and xylazine hydrochloride (9 mg/kg) and placed in a stereotaxic frame. 250 nl of Botox solution (0.250 U/ul) were bilaterally injected into the SC with the following coordinates: −3.65 to approximately −4.0 mm from bregma (anterior-posterior axis), and 1.4-1.2 mm ventral (dorsal-ventral axis, from pial surface), 0.4-0.6 mm from the midline (medial-lateral axis). Animals were sacrificed 30 days post-intravitreal injection.

### Tissue processing and immunofluorescence

Mice were terminally anaesthetized with chloral hydrate (600 mg/kg, i.p.; in Pisa) or pentobarbital (30 mg/animal, i.p.; at UCL) and transcardially perfused with PBS followed by 4% paraformaldehyde (PFA). Brains were post-fixed (4% PFA, 3 h), cryoprotected (30% sucrose, 24–72 h), embedded in OCT and cryosectioned coronally at 50 µm. Free-floating sections were collected serially from the inferior colliculus to the anterior hippocampus. Sections were permeabilized (0.3% Triton X-100, 30 min), blocked (20% donkey serum, 1% BSA, 0.3% Triton X-100, 2 h) and incubated with primary antibodies (3 h at room temperature, then overnight at 4 °C). The following primary antibodies were used: mouse anti-tau Tau13 (1:300, BioLegend 835204), chicken anti-GFP (1:500, Aves Labs GFP-1010), rabbit anti-GFP (1:500, Abcam ab290), rabbit anti-cl.SNAP25 (1:300, kindly gifted by Prof Ornella Rossetto, University of Padua), chicken anti-Homer1 (1:500, SYSY 160 006). Sections then were incubated with Alexa Fluor-conjugated secondary antibodies (1:1000, Invitrogen; 4 h at room temperature), counterstained with DAPI and mounted in Ibidi mounting medium.

### Primary hippocampal neuron preparation

Embryonic hippocampal neurons were isolated from 16-17 days old (E16-17) C57BL/6 embryos as previously described (Panzi et al., 2023). Briefly, hippocampi were dissociated with Accumax (Invitrogen, #00-4666-56) and warm Hanks’ balanced salt solution (HBSS, ThermoFisher, #14175053) in a 1:1 ratio at room temperature. Neurons were resuspended in plating medium, with Minimum Essential Medium (MEM, ThermoFisher, #41090028), 10% v/v heat-inactivated horse serum, 38 mM NaCl, 0.6% v/v glucose, 1x GlutaMAX (ThermoFisher, #35050–038), and plated on 13 mm glass coverslips or 6-well plates previously coated with 1 mg/ml poly-L-lysine (Sigma-Aldrich, #P2636) in borate buffer (0.15 M, pH 8.5). Neurons were cultured for 12-15 days in Neurobasal media, 1% penicillin/streptomycin, 1% glucose, 1% GlutaMAX supplement (Thermo Fisher, #35050061) and 1x B27 (Thermo Fisher, #17504044). At days-in-vitro 7 (DIV7), neurons were transfected using a solution with 1 µl of Lipofectamine 2000 (ThermoFisher #11668027) for every 0.75 µg DNA in 400 µl Neurobasal medium. Neurons were incubated with transfection solution for 30 min at 37°C and 5% CO2, and then kept in culture medium. For viral transduction, neurons were infected at DIV5 with the AAV2/2 vectors encoding eGFP-T2A-human 1N4R tau WT or P301S (1 × 10^12^ viral genomes/well).

### Immunofluorescence of primary neurons

At DIV 14, primary hippocampal neurons cultured on coverslips were fixed with 4% PFA and 4% sucrose in PBS for 30 min. Neurons were permeabilised in blocking solution (5% BSA, 0.1% saponin in PBS) for 1.5 h at room temperature, and then incubated with primary antibodies overnight at 4°C. The following primary antibodies were used: mouse anti-FLAG (Sigma-Aldrich #F1804), chicken anti-ßIII tubulin (, SYSY #302-306). Neurons were then washed three times in PBS and incubated with AlexaFluor-conjugated secondary antibodies (1:500, Thermo Fisher) for 1.5 h, at room temperature. Coverslips were washed in PBS, then mounted on glass slides with Mowiol. Cells were imaged using a Zeiss LSM 980 equipped with AiryScan2 with a 63x Zeiss Plan-Apochromat 63x /1.4 NA Oil (NA 1.4, FWD 0.19 mm). Images were processed and analysed using ImageJ/FIJI.

### Western blot

At DIV 11, primary neuron lysates were prepared in RIPA buffer (50 mM Tris-HCl pH 7.5, 150 mM NaCl, 1% NP-40, 0.5% sodium deoxycholate, 0.1% sodium dodecylsulfate, 1 mM EDTA, 1 mM EGTA) with Halt™ protease and phosphatase inhibitor cocktail (1:100, Thermo Fisher #78445), and incubated on ice for 30 min. Lysates were spun at 21,000 g at 4°C for 30 min. Samples were prepared with Laemmli sample buffer (Bio-Rad #1610747), incubated at 95°C for 5 min and loaded into 4-20% Tris-Glycine-SDS gels (Bio-Rad #4561095). Proteins were transferred onto PVDF membranes with a semi-dry Trans-Blot Turbo Transfer system (Bio Rad). Membranes were blocked in 5% milk in Tris-buffered saline containing 0.1% Tween-20 (TBS-T) for 1 h at room temperature, then incubated with primary antibodies overnight at 4°C. The following primary antibodies were used: mouse anti-hTau (Tau13, Biolegend #835204), anti-Tau (DA9, produced by Eli Lilly), rabbit anti-GFP (Abcam #ab290). After washes, membranes were incubated with the appropriate secondary antibody conjugated with horseradish peroxidase (HRP; DAKO, Denmark) for 1h at room temperature and washed again in TBST. Immunoreactivity was detected using chemiluminescent substrates (Luminata Crescendo/Classico, Merck Millipore) and the ChemiDoc Touch Imaging System with Bio-Rad ImageLab software. Finally, membranes were treated with Coomassie staining (0.1% Coomassie Blue R250, 45% methanol, 10% acetic acid) to visualise total protein load.

### Image acquisition

Imaging was performed on a spinning disk confocal microscope (Cairn Research) controlled by VisiView. Whole-slide overviews were acquired with a 10x air objective (Nikon Plan-Apochromat Lambda D, NA 0.45) to identify eGFP-positive regions of interest in the SC and LGN. For quantitative analysis, regions were imaged with a 40x oil objective (Nikon Plan-Fluor, NA 1.3) and the whole SC was imaged in three sections per animal. Z-stacks of 21 sections were acquired at 1.5 µm intervals, but only the central 10 were used for quantification to avoid blurred edge planes.

Alternatively, imaging was performed on a Nikon SoRa SDC spinning disk with a 60x oil objective (1.4 NA) and SoRa disk (2.8x) for higher resolution of the Homer 1-positive post-synaptic domains. An average of ten images (single z-planes) were acquired from up to three eGFP-positive SC in three animals per experimental group.

### Image analysis

Image analysis was performed in Fiji/ImageJ using semi-automated macros.

For the analysis of BoNT/A activity in the SC, cl.SNAP25 fluorescence intensity was measured on the raw images for each z-plane. A hierarchical averaging of the data was then applied, from all z-planes per image, to six images within each section and three sections per animal. Values were normalized to the average value in the hTau WT + BoNT/A samples.

For eGFP and hTau expression in SC and OT, and tau transfer in the SC, eGFP and Tau13 fluorescence intensities were measured for each z-plane on raw images, and inside the eGFP mask (**Figure S2–3**). The eGFP mask was created on the eGFP channel using the auto-threshold plugin (method: Otsu), and a selection 1 pixel wider than the signal was created on each z-plane using the mask. Similarly, the Tau13 mask was generated on the Tau13 channel, and a selection was created on the channel signal. To quantity hTau released by donor neurons in the SC, the eGFP mask was then subtracted to a mask generated on the Tau13 channel, thus obtaining hTau “outside eGFP mask”. A hierarchical averaging of the data was then applied, from all z-planes per image, to six images within each section and three sections per animal. Values were normalized to the average value of hTau WT ± BoNT/A samples processed in the same batch.

For the analysis of hTau transfer to post-synaptic arears of acceptor neurons, the total Tau13 mean fluorescence intensity was measured for each image before a mask created on the eGFP channel (by default auto-threshold) was subtracted, thus obtaining a “transferred Tau13” (Tau13 outside eGFP mask) image (**Figure S4**). A mask on the Homer1 channel was then created (by default auto-threshold) and subtracted to the “transferred Tau13” image, thus obtaining the “transferred Tau13 in Homer1-positive domains”. Finally, the percentage of hTau transferred to post-synaptic elements in acceptor neurons relative to total hTau was calculated, following the averaging per section, and per animal.

### Statistical analysis

Statistical analyses were performed in GraphPad Prism 11. Outliers were identified with the ROUT method (Q = 0.5%) and removed. In the box plot, the mean values for each section (smaller dots) and the average per animal (bigger dots) are displayed with colour-coding per animal to show data variability. The statistical analysis was performed on the mean values per animal (n=3-5 per experimental group) by unpaired two-tailed t-test with Welch’s correction (two datasets) and two-way ANOVA with uncorrected Fisher’s multiple comparison test (grouped analysis). Significant differences were determined by p-value < 0.05 (*).

## Acknowledgements

This work was supported by a UK Dementia Research Institute award (UKDRI-1204), a Wellcome Trust Senior Investigator Award (223022/Z/21/Z), and funding from the Ministry of Trade, Industry and Energy (MOTIE) and the Korea Institute for Advancement of Technology (KIAT) through the ‘International Cooperative R&D Program’ (Task No. P0028350) to G.S. C.P. was supported by an Alzheimer’s Society PhD Studentship (Grant 520) and S.S. by a Pat Harris PhD Studentship. We thank Dr Giulia Massaro and the UCL GeneTxNeuro Vector Core Facility for AAV production, Dr Marc Aurel Busche (UK DRI at UCL) for the AAV backbone, the members of the Hong laboratory (UK DRI at UCL) for their help with the Homer 1 staining protocol, and Prof Ornella Rossetto and Prof Cesare Montecucco (University of Padua) for providing the anti-cl.SNAP25 antibody. We thank members of the Schiavo laboratory for critical discussions. This work is dedicated to the memory of our beloved co-author Prof Matteo Caleo, who passed away during the course of these experiments and whose contributions were invaluable to this study.

## Author Contributions

C.P. designed and performed the *in vivo* tau-transfer and BoNT/A experiments, developed the Fiji analysis macros, analysed data, and wrote the manuscript. A.M. imaged and analysed brain slices for post-synaptic transfer analysis, contributed to writing and supervision. S.S. performed the staining for the post-synaptic transfer analysis. E.N., R.G., L.R. performed the AAV intraocular injections. R.G. and M.E.C. contributed reagents and retinal analysis. E.M. contributed to experimental design, analysis and supervision. M.C. contributed to study design. L.R. performed intracranial BoNT/A injections and contributed to experimental design. G.S. conceived and supervised the study, edited the manuscript and provided funding. All authors approved the final version of the manuscript.

## Declaration of Competing Interests

C.P. is currently employed by F. Hoffmann-La Roche. G.S. and A.M. have an active research collaboration with Eli Lilly and Company. The remaining authors declare no competing interests.

---

**Figure S1.**
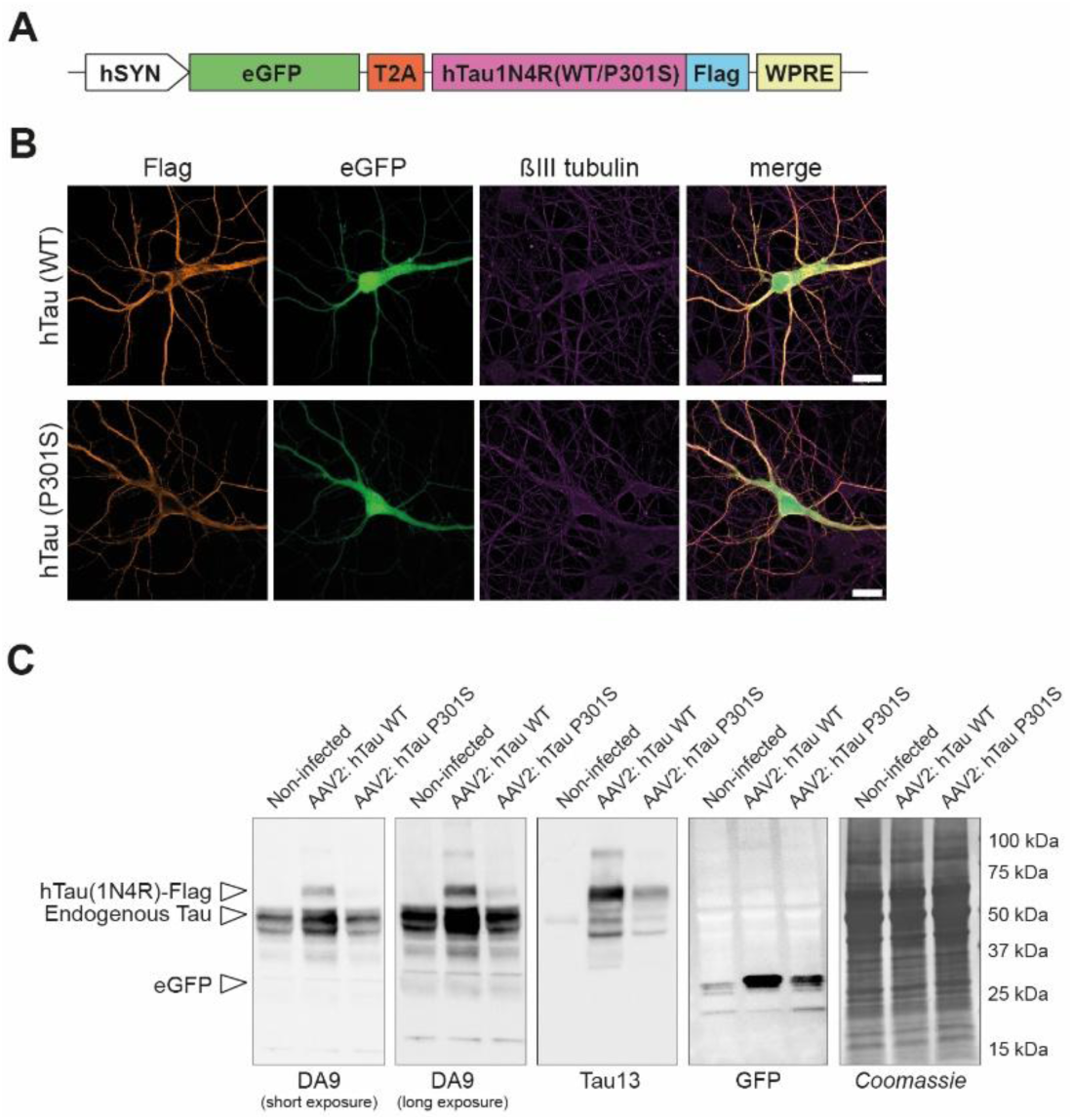
Validation of AAV2/2 vectors in primary hippocampal neurons. (**A**) Schematic representation of the pAAV2/2-hSYN-eGFP-T2A-hTau1N4R(WT/P301S)-Flag plasmids used in this study. (**B**) Primary mouse hippocampal neurons transduced with the AAVs show the expression of both eGFP (green) and hTau WT or P301S after immunolabeling for the Flag-tag (magenta). ßIII-tubulin is used as neuronal marker (cyan). Scale bar: 20 μm. (**C**) Western blot of primary mouse hippocampal neurons transduced with the AAVs and non-infected control, to confirm the correct cleavage and distinct expression of eGFP (~27 kDa) and hTau1N4R(WT/P301S)-Flag (~65 kDa). Whilst the DA9 antibody recognizes both the endogenous mouse tau and the overexpressed construct, the Tau13 antibody is specific for the hTau isoform. Coomassie staining was used as protein loading control.

**Figure S2.**
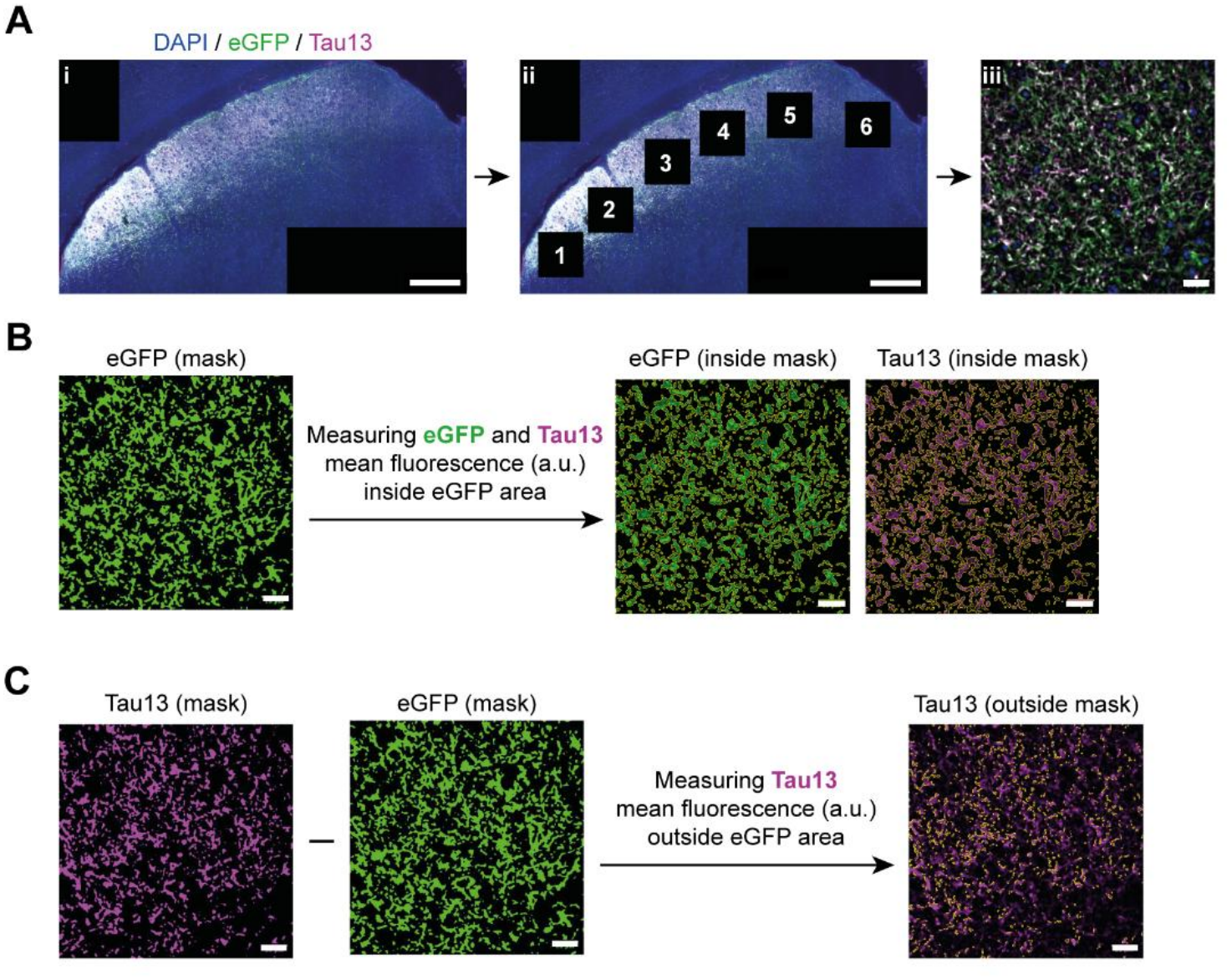
Analysis pipeline for eGFP and hTau expression, and hTau transfer in the superior colliculus. (**A**) Representative images of the SC of a mouse injected with the hTau 1N4R (WT) AAV, which drives the expression of eGFP (green) and hTau (Tau13, magenta). DAPI staining (blue) was used to monitor the nuclei. Six areas (z-stacks) were selected form three eGFP-positive SC per animal, four-to-five animals per experimental group. Scale bar: 200 μm (i-ii) and 20 μm (iii). (**B**) For each z-plane, a mask on the eGFP channel was created (yellow lines), and eGFP and Tau13 mean fluorescence was measured “inside eGFP mask” to check for AAVs expression levels in the RGC axon terminals. (**C**) To quantity hTau released from donor neurons, the eGFP mask was subtracted to a mask generated on the Tau13 channel, thus obtaining “hTau outside eGFP mask”.

**Figure S3.**
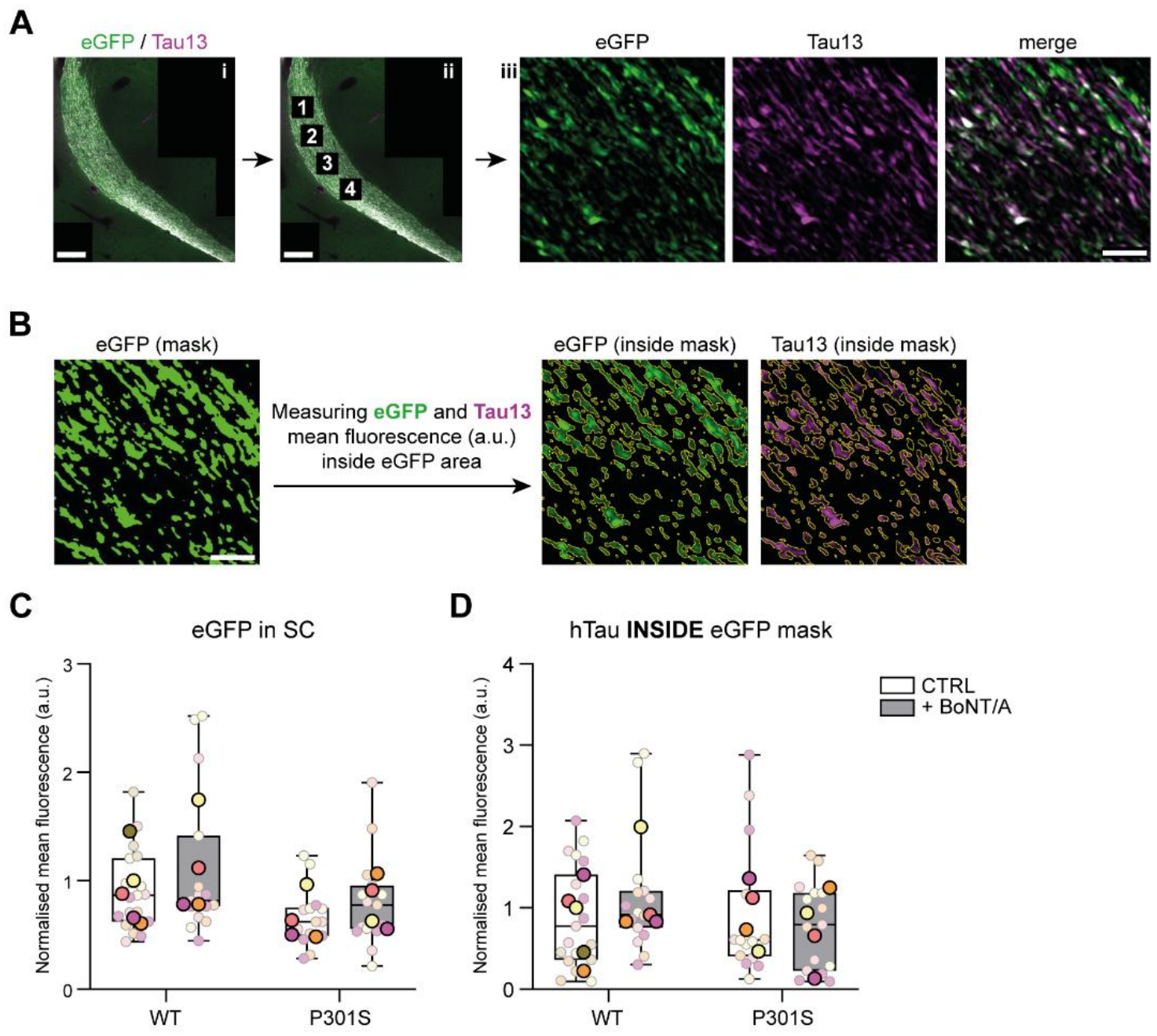
eGFP and hTau expression in the optic tract. (**A**) Representative images of the OT of a mouse injected with the hTau 1N4R (WT) AAV, with the tandem expression of eGFP (green) and hTau (Tau13, magenta). Four areas (z-stacks) were selected from four eGFP-positive OT per animal, four-to-five animals per experimental group. Scale bar: 150 μm (i-ii) and 25 μm (iii). (**B**) For each z-plane, a mask on the eGFP channel was created (yellow lines), and eGFP and Tau13 mean fluorescence was measured “inside eGFP mask” to check for AAVs expression in the OT. Quantification of mean fluorescence intensity of (**C**) eGFP and (**D**) hTau inside eGFP mask in the OT of animals injected with hTau (WT/P301S) AVVs in the vitreous at day 0, and injection of either BoNT/A (or control) in the SC at day 5. Values were normalised for the fluorescence intensity in the WT ± BoNT/A samples processed during the same immunofluorescence batch. Data showed in the box plot were collected from four animals per group (five animal in hTau WT CTRL group), four sections per animal. Two-way ANOVA with uncorrected Fisher’s multiple comparison test was used to compare the mean fluorescence intensities per animal (larger dots in the graph; ns p>0.05).

**Figure S4.**
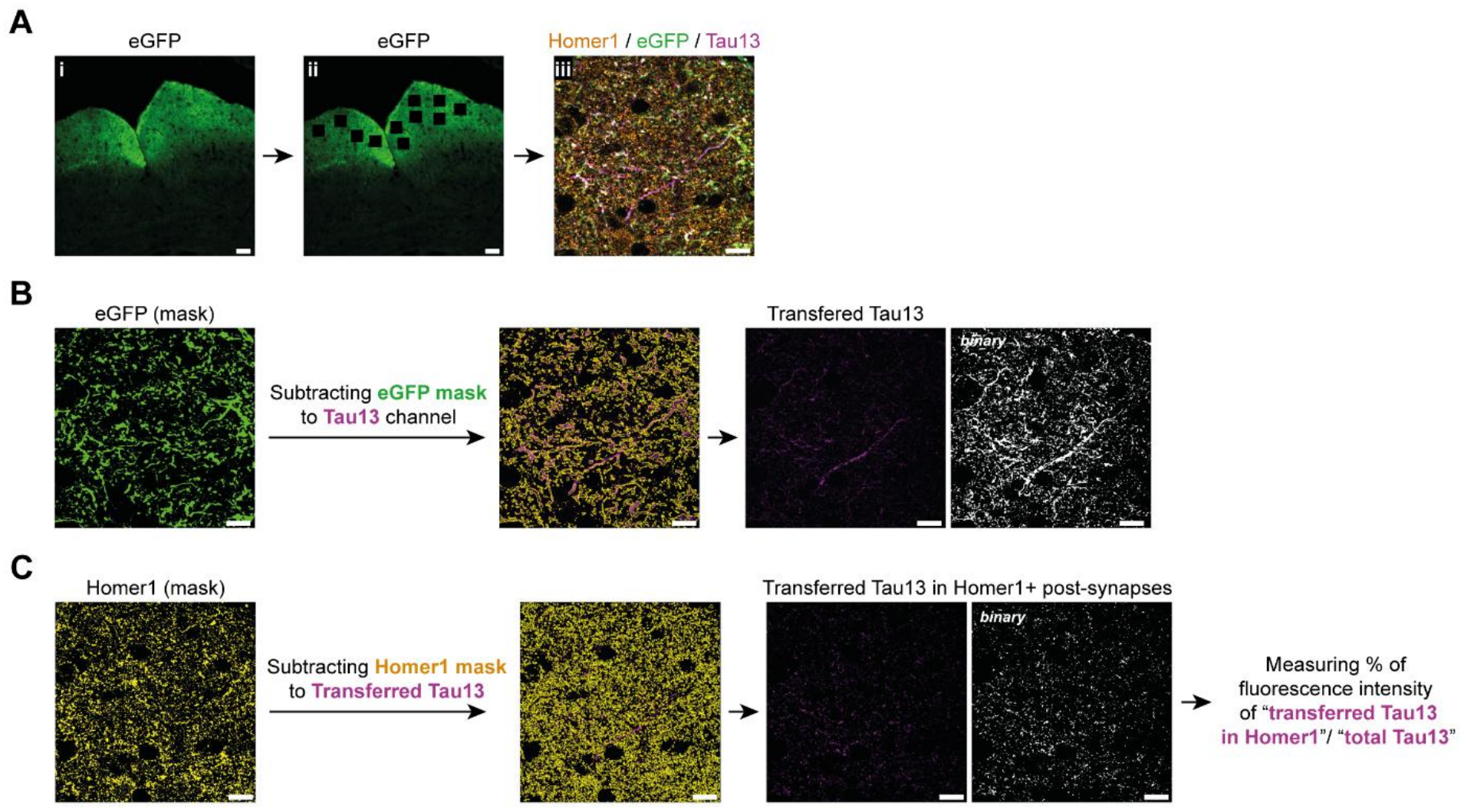
Analysis pipeline for hTau transfer in post-synaptic domains in the superior colliculus. (**A**) Representative images of eGFP-positive SC in an animal injected with the hTau P301S AAV (i). Ten images (single z-plane) were acquired from up to three eGFP-positive SC per animal, three animals per experimental group (ii). The higher magnification image (iii) shows the overlay between eGFP (green), Tau13 (magenta) and Homer1 (orange). Scale bar: 100 μm (i-ii) and 10 μm (iii). (**B**) For each image, the total Tau13 mean fluorescence intensity was measured before a mask created on the eGFP channel was subtracted, thus obtaining a “transferred Tau13” (Tau13 outside eGFP mask) image. (**C**) A mask on the Homer1 channel was then created and subtracted to the “transferred Tau13” image, thus obtaining the “transferred Tau13 in Homer1-positive domains”. Finally, the percentage of hTau transferred to post-synaptic elements in acceptor neurons relative to total hTau was calculated.

